# Self-reactive TCRs recognizing diverse antigen-presenting molecules drive differentiation along the human unconventional PD-1^+^ CD8αα^+^ TCRαβ^+^ lineage

**DOI:** 10.64898/2026.12.17.774902

**Authors:** Kaiyi Zhang, Thomas Michiels, Eva Pascal, Lucas Deseins, Glenn Goetgeluk, Robrecht De Vos, Joline Ingels, Niels Vandamme, David Vermijlen, Stijn De Munter, Bart Vandekerckhove

## Abstract

Human PD-1^+^ CD8αα^+^ TCRαβ^+^ unconventional T cells (UTCs) form a polyclonal, agonist-selected lineage related to murine CD8αα intestinal intraepithelial lymphocytes. The specificity of the T-cell receptor (TCR) and its role in lineage choice remain unclear. Here, we studied thymic UTC and their phenotypically and transcriptionally similar counterparts generated in ThymoSpheres Cultures (TSC). We show that precursors transduced with UTC-derived TCRs (uTCRs), but not those transduced with conventional T cell-derived TCRs, differentiate to mature UTCs. Genetic disruption of antigen-presentation pathways identifies β2-microglobulin-dependent, MHC class II-dependent and CD1c-dependent uTCRs. UTC-derived TCRs seem to recognize nonpolymorphic epitopes, as reactivity has been observed against autologous and allogeneic human cells. Finally, uTCRs reacted to cells harvested from developing TSCs and fresh thymocytes, suggesting that the ligand was presented by hematopoietic cells. Our findings suggest that human PD-1^+^ CD8αα^+^ TCRαβ^+^ UTCs share a TCR-dependent developmental pathway while retaining diverse recognition properties, linking thymic agonist selection to a broadly self-reactive TCR repertoire.

## Introduction

Human PD-1^+^ CD8αα^+^ TCRαβ^+^ unconventional T cells (UTCs) are a polyclonal T-cell population with features of agonist selection and developmental similarities to murine TCRαβ⁺CD8αα⁺ unconventional intestinal intraepithelial lymphocytes (uIELs) (Verstichel et al., 2017; Park et al., 2020; Billiet et al., 2023). Initially identified as a CD10⁺PD-1⁺ TCRαβ⁺ population in the human thymus, UTCs arise from immature thymocytes following strong TCR stimulation and are enriched for early TCRα rearrangements, suggesting that their selection occurs at the early double positive stage before the conventional thymic selection checkpoint (Verstichel et al., 2017). The TCR repertoire of UTCs is enriched for sequence features associated with self-reactivity, consistent with a developmental history based on agonist selection (Billiet et al., 2023). Subsequent studies identified related populations in human blood and tissues, characterized by reduced expression of CD8β, and expression of Helios, Hobit and killer-cell immunoglobulin-like receptors (KIRs) (Li et al., 2022; Palmer et al., 2023; Billiet et al., 2023; Heimli et al., 2023).

Agonist selection allows strongly self-reactive thymocytes to differentiate into UTC lineages instead of undergoing clonal deletion (Ashby and Hogquist, 2024). However, the TCR recognition requirements differ considerably between these lineages. Invariant natural killer T (iNKT) and mucosal-associated invariant T (MAIT) cells express semi-invariant TCRs restricted by CD1d and MR1, respectively, and undergo selection through interactions with hematopoietic thymocytes (Koay et al., 2016; Legoux et al., 2019). In contrast, murine CD8αα⁺ IELs express diverse TCRs recognizing classical and non-classical MHC-I or MHC-II molecules, with some receptors exhibiting broad MHC cross-reactivity (Leishman et al., 2002; McDonald et al., 2015; Kurd et al., 2021; Joannou and Baldwin, 2023). Notably, the repertoire of antigen-presenting molecules differs between mice and humans, as mice lack group 1 CD1 molecules (CD1a, CD1b and CD1c) (Adams, 2013). Whether human UTCs share similar TCR recognition properties and whether their TCRs can additionally recognize group 1 CD1 molecules remain unknown.

Recently, we established a ThymoSphere cultures (TSC) system, a variant of the OP9-DL1 cultures system (Schmitt and Zúñiga-Pflücker, 2002), which generates mature UTCs from human hematopoietic progenitors without thymic epithelial cells. Although these *in vitro* T cell differentiation cultures were originally claimed to generate conventional T cells, our flow cytometric and single-cell transcriptome data showed that the bulk of the T cells generated in TSCs display key features of thymic UTC development (Billiet et al., 2024). In addition, the TCR repertoires of TCS-derived T cells and the thymic UTCs share common features, including increased hydrophobicity and cysteine indexes associated with autoreactive TCR repertoires (Billiet et al., 2024). This provides an opportunity to investigate the mechanisms of UTC selection and, in particular, the role of individual TCRs in UTC lineage choice and the nature of the TCR ligands.

Here, we investigated human PD-1^+^ CD8αα^+^ TCRαβ^+^ UTC development and TCR recognition by combining human thymic differentiation in TSCs, genetic disruption of antigen-presenting pathways, single-cell transcriptomics, TCR cloning and analysis of reporter cells expressing UTC-derived TCRs (uTCRs). We show that uTCRs support differentiation toward mature UTCs and recognize autologous and allogeneic cells through different antigen-presenting pathways, including β2m-associated, MHC-II-associated and CD1c-dependent recognition. Furthermore, uTCRs recognize cells from developing TSCs and freshly isolated thymocytes, supporting agonist selection of UTCs by thymic hematopoietic cells. Together, our findings indicate that human PD-1^+^ CD8αα^+^ TCRαβ^+^ UTCs share a TCR-dependent developmental pathway while retaining diverse antigen-recognition properties and broad self-reactive potential.

## Results

### 1. UTC precursor activity of thymic T cell precursors in TSCs

We previously showed that human CD34+ hematopoietic precursor cells isolated from cord blood (CB-HPCs) generate mature UTCs in ThymoSphere cultures (TSC) (Billiet et al., 2024). Here, TSC were initiated with different stages of thymic T-cell precursors including CD34⁺CD1a⁻ hematopoietic progenitor cells (T-HPCs), CD34^⁺/dim^ CD1a^⁺^ early T-cell progenitors (ETPs), CD34^⁻^ CD1a^⁺^ FSC^hi^ CD4^⁺^ CD8^⁻^ immature single-positive cells (CD4ISPs), and FSC^hi^ CD4 CD8 double-positive blasts (DP blasts) (**Fig. S1A, S1B**). Each population was cultured independently as previously described (Billiet et al., 2023) and analyzed during subsequent differentiation. After 4 weeks of culture, CD3^+^ TCRαβ^+^ CD4^-^ CD8^+^ CD1a^-^ CD27^+^ mature UTCs arose from the TS cultures in the absence of exogenous stimulation (**Fig. 1A**). HPCs and ETPs retained substantial proliferative capacity and generated large numbers of mature UTCs after prolonged culture, whereas CD4ISPs and DP blasts showed limited expansion but still retained the capacity to generate mature UTCs (**Fig. 1A**). These findings indicate that UTC precursor activity is preserved up to the DP blasts stage. Furthermore, as TSC do not contain thymic epithelial cells and late T cell precursors only generate T cell lineage cells, UTC selection likely involves thymocyte-thymocyte interactions, resembling the selection mechanisms described for MAIT and iNKT cells (Coles and Raulet, 2000; Seach et al., 2013).

**Fig. 1.**
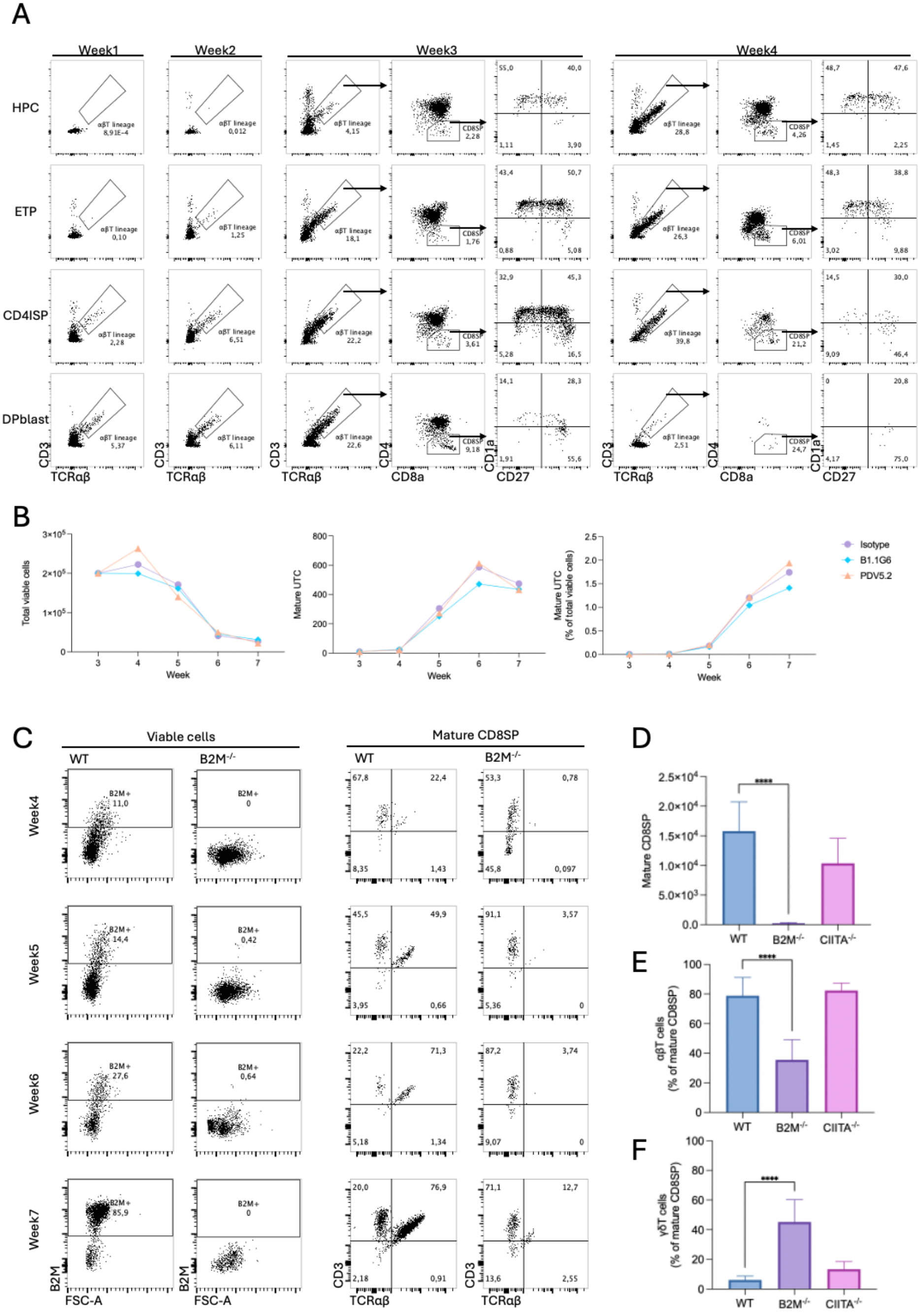
UTC development from distinct thymic precursors. (**A**) UTC generation from different thymic precursors. Plots showed the results of week 1-4. Mature UTCs were identified as CD3⁺ TCRαβ⁺ CD8α⁺ CD4⁻ CD1a⁻CD27⁺. (**B**) Antibody-mediated blockade of β2M (B1.1G6), or HLA class II (PDV5.2) on UTC development. (**C**) UTC development in TS culture initiated from mock-knockout (WT) and B2M-knockout (Β2M^-/-^) ETPs. The left two columns were gated on viable cells, the right two columns were gated on mature CD8SP. (**D-F**) Quantification of T-cell development in week7 TS culture started with mock-knockout (WT), Β2M-knockout(Β2M^-/-^), and CIITA-knockout (CIITA^-/-^) ETPs. Data are presented as mean ± SD from 3 independent experiments using 3 ETPs donors. ****P < 0.00001.

### 2. UTC development is β2m-dependent

We used antibody blockade and gene knockout experiments to identify the molecules involved in UTC agonist selection. TSC were set up with CD34^⁺^ ETP, harvested at week 3 and the developing cells were re-seeded on MS5-DLL4 monolayers in the presence of blocking antibodies. At week 3, TSC contain immature CD3^+^ DP cells but no mature agonist-selected CD8^+^ T cells (**Fig. S1C**). Antibody-mediated blockade of β2m reduced the percentage of mature CD3^+^ TCRαβ^+^ CD4^-^ CD8^+^ CD1a^-^ CD27^+^ UTCs, whereas HLA class II blockade had no detectable effect (**Fig. 1B**). Consistent with these findings, genetic disruption of β2m profoundly impaired the generation of mature UTCs (**Fig.1C**), while CIITA knockout progenitors retained the capacity to generate mature UTCs comparable to control cells (**Fig. 1D**). Within the small population of mature CD8SP cells, β2m knockout significantly reduced the proportion of αβT cells while increasing that of γδT cells (**Fig. 1E, 1F**), consistent with previous findings (Zijlstra et al., 1990; Correa et al., 1992). These two approaches suggest that UTC agonist selection depends to a large degree on β2m-associated molecules expressed by thymocytes, but not or to a lesser degree on MHC class II molecules.

### 3. UTC-derived TCRs drive differentiation to mature UTCs

Studies of murine uIELs have shown that TCR specificity determines lineage fate. TCRs isolated from uIELs or their thymic precursors preferentially directed developing thymocytes toward the uIEL lineage upon transgenic expression in developing T cells (McDonald et al., 2014; Mayans et al., 2014). We therefore asked whether TCRs derived from human UTCs (uTCRs) similarly promote UTC development.

We cloned 3 representative uTCRs from previously published scTCR-seq dataset for functional analysis (Billiet et al., 2024) (Table S1). uTCR1 (Clone28) was the most abundant clone detected within the mature UTC population. uTCR2 (Clone5962) and uTCR3 (Clone16079) express a TRA or TRB chain that occurred frequently in an independent CB-derived UTC dataset (Billiet et al., 2023). As controls, a CMV_pp65_-specific TCR (cTCR1), a GP100-specific (cTCR2) and a HA-2-specific (cTCR3), all of them HLA-A2 specific, were included as a conventional TCR control. We fused codon-optimized human TCR variable regions with of murine TCR constant domains to minimize mispairing with endogenous TCR chains and to facilitate the detection of the introduced TCRs. A mouse TCR specific monoclonal antibody (mTRBC)was used to detect the expression of introduced TCRs.

ETPs from 3 thymic donors were transduced to express the TCRs, followed by 6 weeks culture in the TSC (**Fig. 2A-D**). uTCR-transduced cells expanded efficiently during early culture and differentiated to mature CD8SP cells (**Fig. 2E**). In contrast, cTCR1-transduced cells were not enriched within the mature CD8SP compartment but were virtually absent from mature UTCs at the end of culture (**Fig. 2E**). In Donor 3, we additionally included 2 conventional TCRs targeting GP100 (cTCR2) or HA2 (cTCR3) as controls. In the absence of their respective ligands, precursors transduced with cTCR2 or cTCR3 showed a similar lack of mature T cell generation in the absence of the ligand (**Fig. 2F**), in line with a previous report (Snauwaert et al., 2014). To account for differences in initial transduction efficiency between individual TCRs, the frequency of mTRBC+ cells within the mature T-cell population was normalized to that observed at week 1 of TS culture; cells expressing uTCRs showed higher retention (**Fig. 2G**). After 6 weeks, the mature CD8SP population contains a significant proportion of uTCR-transduced cells, whereas mature cTCR-transduced cells are virtually undetectable (**Fig. 2H**). Thus, UTC-derived TCRs, but not the conventional TCR, induces differentiation to mature UTC lineage cells.

**Fig. 2.**
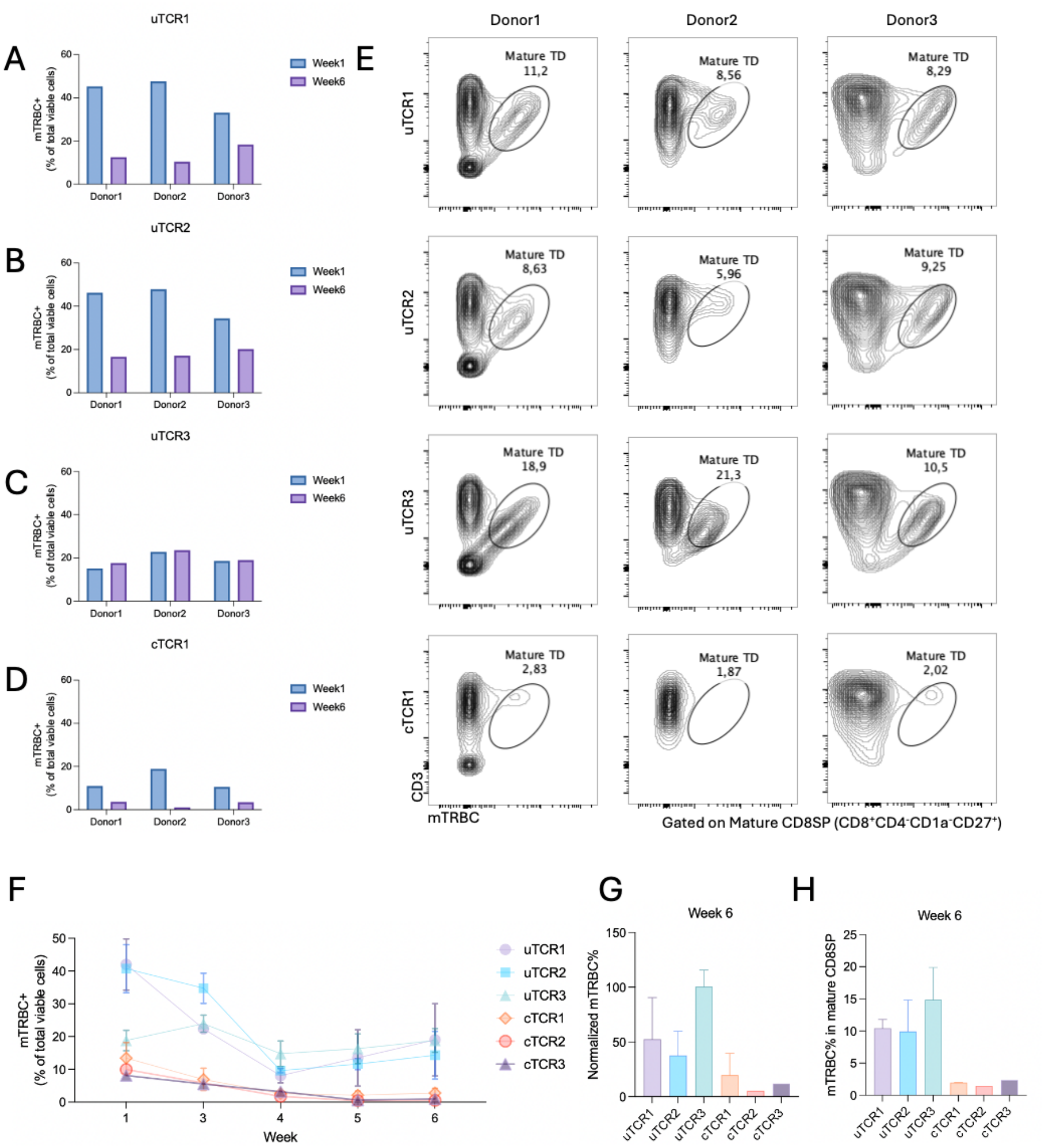
uTCR-dependent differentiation toward mature UTCs (**A-D**) The proportion of mTRBC^+^ cells among total viable cells one week after retrovirus transduction and following 6 weeks of TS culture; data are presented separately for each donor. (**E**) Flow cytometry plots gated on mature CD8SP cells (CD4^-^ CD8^+^ CD1a^-^ CD27^+^) after 6 weeks of TS culture. mTRBC^+^ cells are retained only in the uTCR-expressing cultures. (**F**) Statistics of mTRBC^+^ cells in uTCR- or cTCR-transduced TS cultures from week1 to week6. (**G**) Normalized mTRBC^+^ proportion among total viable cells at week 6. Fold enrichment of mTRBC+ cells within the mature T-cell population relative to the frequency of mTRBC+ cells at week 1 of TS culture. (**H**) The proportion of mTRBC^+^ cells among CD8SP cells after 6 weeks of TS culture. Data are presented as mean ± SD.

### 4. Single UTC-derived TCRs exhibit broad β2m-associated recognition

To investigate the ligand recognition patterns of uTCRs, the three selected uTCRs above and as control the cTCR1 were expressed in healthy donor PBMC-derived T cells by retroviral transduction. TCR reactivity was assessed by measuring the percentage of CD137⁺ T cells following co-culture with different target cells, using mock-transduced T cells from the same donor as baseline controls. Importantly, none of the three uTCRs showed significant reactivity to MS5-DLL4 cells, while all uTCRs showed weak reactivity to freshly isolated thymocytes from unrelated donors, confirming the notion that thymocyte-thymocyte interactions induce agonist selection. (**Fig. S2A**). When tested against a random panel of cell lines, uTCR2 and uTCR3 responded strongly to JY cells, a human Epstein-Barr virus (EBV)-immortalized B-cell lymphoblastoid cell line. (**Fig. 3A**). In contrast, the CMV_pp65_-specific cTCR1 was activated only by CMV_pp65_-expressing JY cells (**Fig. 3A**). Recognition of JY cells by uTCR2 and uTCR3 was partially inhibited by pre-incubation with an anti-β2m antibody but was unaffected by MHC class II blockade (**Fig. 3B**), suggesting recognition of β2m-associated molecules. This was further supported by β2m and CIITA knockout experiments in JY cells (**Fig. 3C, D**).

**Fig. 3.**
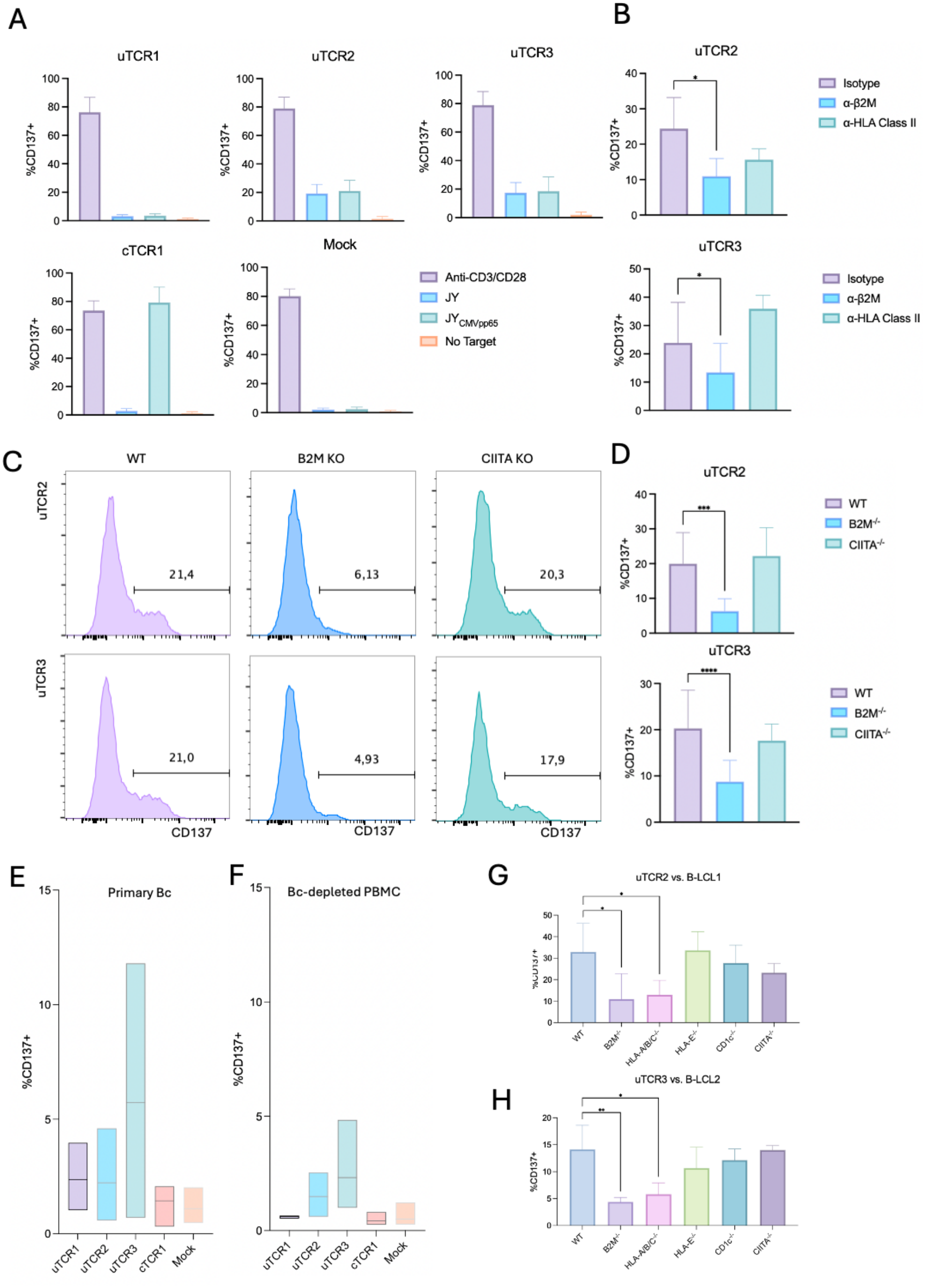
uTCRs recognize allogeneic B-LCL through classical HLA class I molecules. (**A**) Reactivity test using recombinant TCR-expressing PBMCs as effectors and JY cells as targets (E:T = 2:1). TCR activation was measured by surface CD137^+^ within mTRBC^+^ effector population. Mock-transduced PBMC were included as baseline readout. Anti-CD3/CD28 stimulation served as a positive control. (**B**) Antibody-mediated blockade of β2M or HLA class II on the recognition of JY cells by uTCR2 (top) and uTCR3 (bottom). Isotype-matched antibodies served as controls. (**C-D**) Representative flow cytometry histograms and statistics of reactive T cells following co-culture with JY cells. (**E-F**) Reactivity test against primary B cells isolated from 4 independent donors (E), and the donor-matched B-cell-depleted PBMCs (F). Boxes showed the range with horizontal lines indicating the mean. (**G-H**) Statistics of uTCR2 (G) and uTCR3 (H) reactivity against genetically modified B-LCLs. Data are presented as mean ± SD from >4 donors. *P < 0.05; **P < 0.01; ***P < 0.001; ****P < 0.0001.

To determine whether this recognition was restricted to JY cells, we extended the analysis to EBV-transformed B-cell lines (B-LCLs) of 3 additional donors, and primary B cells isolated from 4 donors. Both uTCR2 and uTCR3 recognized all tested B-LCL targets, although reactivity varied between donors (**Fig. S2B**). Neither mock-transduced nor cTCR1-expressing T cells showed comparable responses. Importantly, recognition of primary B cells demonstrated that EBV transformation was not required for uTCR activation (**Fig. 3E**). PBMCs depleted of B cells of the same donors did not trigger the same degree of uTCR activation (**Fig. 3F**).

To further define the antigen-presenting pathways involved in target recognition by uTCR2 and uTCR3, we generated a panel of genetically modified JY and B-LCLs and examined their capacity to activate the respective TCRs. Consistent with the earlier experiments, disruption of β2m markedly impaired recognition of B-LCLs by both uTCRs, whereas CIITA knockout did not affect their activation, suggesting that they are likely recognizing antigens presented by β2m-dependent molecules (**Fig. S2C-D**). We further examined the contribution of classical HLA class I molecules (HLA-A, HLA-B and HLA-C), the non-classical HLA-E and a β2m-associated lipid-presenting molecule CD1c.

Simultaneous knockout of HLA-A, HLA-B, and HLA-C (HLA-A/B/C^⁻/⁻^) in target cells significantly reduced the activation of uTCR2 and uTCR3. In contrast, knockout of either HLA-E or CD1c did not affect their reactivity (**Fig. 3G, H**). These results suggest that recognition of different target cells by uTCR2 and uTCR3 is largely mediated by classical HLA class I molecules. Importantly, whether the observed reactivity was artefactual alloreactivity or broad reactivity towards autoantigens we could not assess. We therefore focused our subsequent analysis on uTCRs from HLA-typed donors, for which autologous B-cell lines were also available to assess TCR reactivity.

### 5. UTC-derived TCRs display autoreactivity

To show the presence of autoreactivity, a novel set of TCRs was generated and analyzed. Mature UTCs from the postnatal thymus (UTC-PNT) of two HLA-typed donors were sorted for single cell analysis (**Fig. S3A, S3B**). In addition, from these same 2 donors, ETPs were cultured in TSC, and mature UTCs (UTC-TS) were sorted (**Fig. S3B**). Single-cell RNA and TCR sequencing using the 10x Genomics 5’ platform was performed on all 4 samples and yielded 43,313 cells (**Fig.S3C**).

Based on the expression of UTC-lineage markers including Helios (encoded by IKZF2), and KIR family genes, we identified 13 UTC clusters showing transcriptional heterogeneity (**Fig. S3D-F**). These 13 UTC clusters could be further grouped into four states: effector, developing, activated, and cycling (**Fig. S4A. S4B**). The 5 effector UTC clusters (UTC(GZM)1-5) expressed high levels of granzyme and KIR genes. Compared with the effector clusters, the 6 developing clusters including UTC(LTB)1-3, UTC(ZNF683)1-2, and UTC(TOX) expressed higher levels of the early markers MME (CD10), PDCD1, CD8B, LTB, and IKZF2 but lower levels of cytotoxic genes and KIRs (**Fig. S3F**), exhibiting features of less differentiated UTCs. We also identified a cycling UTC cluster expressing MCM2, MCM5, PCNA, and an activated UTC(TNFRSF9) cluster characterized by elevated CD69 and TNFRSF9 (encoding CD137) (**Fig. S4A**). The latter represents a thymus-associated activated UTC population, probably thymic resident, previously observed in postnatal thymus but not in cord-blood-derived UTCs (Billiet et al., 2023). scTCR-seq revealed a polyclonal TCR repertoire in UTCs (**Fig. S4C**). UTCs showed highly consistent gene expression profiles and clustering patterns across donors, while their states differed between TSC- and PNT-derived UTCs (**Fig. 4A**). TS samples were enriched for effector-associated clusters. In contrast, PNT samples contained a larger proportion of developing UTCs (**Fig. S4B**). In general, the transcriptional patterns of UTCs were consistent with our previously published data (Billiet et al., 2024). Interestingly, the clonotype diversity was different comparing UTCs from PNT with those derived from TSC. Ex vivo UTCs isolated from PNT retained a highly polyclonal repertoire, whereas TSC-derived UTCs exhibited greater clonal expansion (**Fig. 4B**). Expanded clonotypes were predominantly found in UTC(GZM)2, an effector UTC cluster showing the highest cytotoxicity, followed by proliferating effector UTC clusters, which suggested that clonal expansion accompanies effector differentiation in the TS system.

**Fig. 4.**
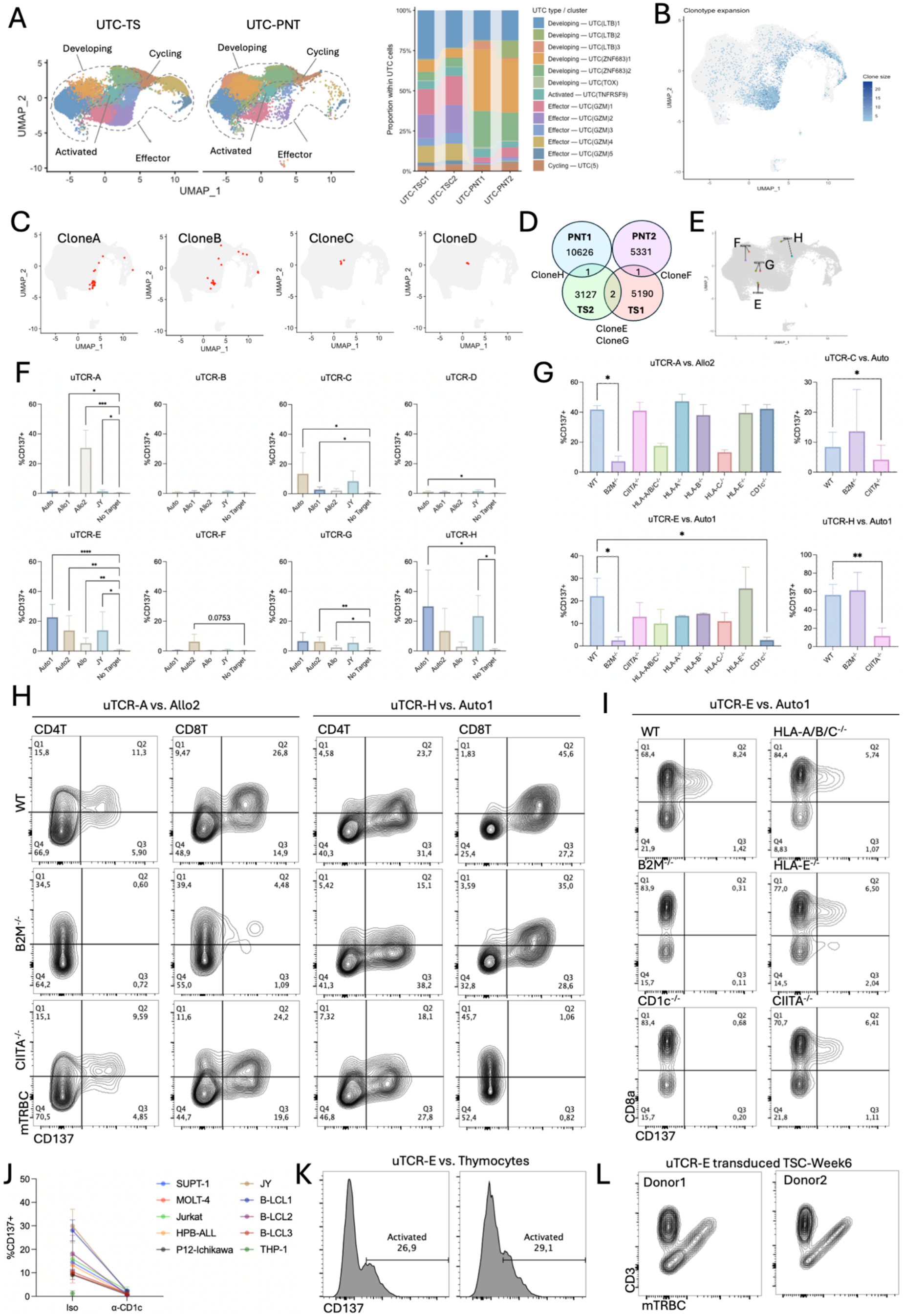
UTC-derived TCRs exhibit distinct molecular dependencies (**A**) UMAP distribution and proportion statistics for each UTC cluster across samples from different sources. (**B**) UMAPs showing TCR clonotype expansion. Darker colors indicate greater clonal expansion; gray indicates non-expanded clonotypes. (**C-E**) UMAP distribution of eight uTCR clonotypes selected for functional characterization (C, E) and the sample origins of 4 clonotypes shared across donors (D). Numbers indicate the number of clonotypes with valid paired TCR sequences detected in each sample. (**F**) Activation of uTCR-expressing PBMC T cells following coculture with autologous or allogeneic B-lymphoblastoid cell lines (B-LCLs) or JY cells, measured as the percentage of CD137⁺ T cells. X-axis indicates their autologous or allogeneic relationship to the uTCR tested. Each bar colors represent a different target B-LCL cell line. (**G**) Activation of uTCRs in response to B-LCLs with indicated gene knockouts. (**H**) mTRBC and CD137 expression of uTCR-C-transduced CD4⁺ (column 1) and CD8⁺ (column 2) T cells to autologous B-LCL2, and uTCR-H-transduced CD4⁺ (column 3) and CD8⁺ (column 4) T cells to autologous B-LCL1 with the indicated gene knockouts. Cells were gated on viable effector cells. (**I**) Activation of uTCR-E-expressing T cells by autologous B-LCLs, which was abolished by B2M or CD1C knockout. Cells were gated on mTRBC^+^ effector cells. (**J**) Activation of uTCR-E by CD1c-expressing tumor cell lines in the presence of anti-CD1c (α-CD1c) or isotype control antibodies (Iso). CD1c-negative THP-1 cells served as a negative control. (**K**) Representative flow cytometry plots showing uTCR-E reactivity against freshly isolated allogeneic thymocytes. Data included results from 2 PBMC donors, cells were gated on uTCR-E expressing (mTRBC^+^) cells. (**L**) Enrichment of uTCR-E expressing cells (mTRBC⁺) among mature CD8 single-positive thymocytes after 6 weeks of TS culture. Data are presented as mean ± SD from at least 4 PBMC donors. *P < 0.05; **P < 0.01; ***P < 0.001; ****P < 0.0001.

Based on maturation state, thymus residency or thymus emigrating, and frequency of occurrence, we selected 8 uTCRs for further functional analysis (Table S1). Clones A and B were the most frequently detected clonotypes, occurring 24 times in UTC-TS1 and 19 times in UTC-TS2, respectively. Both were represented among cytotoxic effector and developing UTC populations (**Fig. 4C**). Clones C and D were the two most frequent clonotypes within the thymic resident UTC(TNFRSF9) cluster of UTC-TS2 (**Fig. 4C**). To investigate whether uTCRs were present across independent biological backgrounds, we searched for shared paired clonotypes. In total 4 clonotypes, named clone E-H, carried identical paired TRA and TRB sequences across the two donors (**Fig. 4D**). Each shared clonotype was represented by a single cell in the respective samples (**Fig. 4E**). Junction sequence analysis confirmed somatically rearranged αβ TCRs, non-templated nucleotide additions were identified in the junctional regions of the shared clonotypes, indicating that their sequences are not entirely germline-encoded. Their TRAV/TRAJ and TRBV gene usage did not correspond to canonical invariant MAIT or iNKT TCR configurations (Table S1).

Among the 8 tested uTCRs, all except two clones, showed varying degrees of reactivity to autologous and allogeneic B-LCLs (**Fig. 4F**). The two most expanded clonotypes, uTCR-A and uTCR-B, were not recognizing autologous B-LCLs, although uTCR-A reacted to an allogeneic cell line. In contrast, two uTCRs derived from activated UTCs (uTCR-C and -D) and the 4 shared across donors (uTCR-E-H) all reacted to at least one autologous B-LCL. Among them, uTCR-C, -E, -G and -H also recognized allogeneic B-LCLs, JY cells, and primary B cells from PBMCs, similar with what we previously observed for uTCR2 and uTCR3 (**Fig. S5A**). Furthermore, when we use TS-derived UTC precursors from the same donor as target cells, up to 5% of effector T cells expressing uTCR-D or uTCR-E became activated (CD137^+^) (**Fig. S5B**). This suggests that the antigens recognized by these two uTCRs are expressed in TS cultures. Together, these findings demonstrated that UTC-derived TCRs recognize a diverse range of cellular targets. The autologous recognition by uTCRs further suggests that a high frequency of autoreactivity is a characteristic of the human uTCR repertoire.

The activation of uTCR-C and uTCR-H by B-LCLs was significantly impaired by CIITA knockout in target cells, indicating their MHC class II-dependent recognition (**Fig. 4G**). Both the MHC-I-dependent uTCR-A and the MHC-II-dependent uTCR-H mediated target recognition when expressed in either CD4⁺ or CD8⁺ T cells, although uTCR-A showed a stronger response in CD8⁺ T cells (**Fig. 4H**). B2M knockout abolished uTCR-A-mediated activation in both CD4⁺ and CD8⁺ T cells, whereas CIITA knockout had no inhibitory effect (**Fig. 4H**, uTCR-A). Interestingly, CIITA knockout strongly reduced uTCR-H-mediated activation in CD8⁺ T cells, whereas a partial response was retained in CD4⁺ T cells (**Fig. 4H**, uTCR-H). These findings indicate that uTCR-mediated recognition of MHC-I- and MHC-II-associated ligands does not strictly require the corresponding CD8 and CD4 coreceptors, respectively, although coreceptor expression may influence the extent of the response. When uTCR-expressing PBMCs were expanded using irradiated feeder cells and PHA, cells expressing uTCR-C and uTCR-H showed a bias toward CD4^+^ T cell expansion, whereas cells expressing other uTCRs, including uTCR-A, tended to expand as CD8^+^ T cells, despite all these uTCRs were originally derived from mature CD4^−^CD8^+^ UTCs (**Fig. S5C**).

Among the β2m-dependent uTCRs, uTCR-E showed a distinct dependence on CD1c, as CD1c knockout completely inhibited its reactivity against both autologous and allogeneic B-LCLs (**Fig. 4I**). Thus, despite their common developmental origin, mature UTCs would carry TCRs with heterogeneous antigen recognition specificities. Previous studies showed that CD1c-restricted autoreactive T cells can recognize leukemia-associated self-lipid antigens and exhibit antileukemic activity (Lepore et al., 2014; Consonni et al., 2021; Szoke-Kovacs et al., 2025). Having identified uTCR-E is CD1c-restricted and autoreactive, we next investigated whether it recognizes all or a subset of CD1c^+^ cells. We examined a panel of human hematological tumor cell lines, including the T-lymphoblastic leukemia lines SUP-T1, MOLT-4, Jurkat, HPB-ALL, and P12-Ichikawa, together with JY and the previously established EBV-transformed B-cell lines. THP-1, a monocytic leukemia cell line lacking CD1c expression, was included as a negative target. Surface CD1c expression of those target cells was assessed by flow cytometry (**Fig. S5D**). uTCR-E recognized all tested CD1c^+^ cell lines, whereas failed to recognize CD1c^-^ THP-1 cells. Moreover, pre-incubation of target cells with an anti-CD1c blocking antibody markedly reduced uTCR-E activation (**Fig. 4J**), further supporting the strict restriction of CD1c in target recognition.

As described above, uTCR-E recognized cells from TS cultures (**Fig. S5B**), as well as thymocytes isolated from a fresh thymus (**Fig. 4K**). Flow cytometric analysis confirmed the absence of detectable B cells and dendritic cells in TS cultures, whereas immature thymocytes expressed high levels of CD1c (**Fig. S5E**). These findings suggested that developing thymocytes could serve as CD1c-expressing targets of uTCR-E. To determine whether uTCR-E-expressing precursors could undergo agonist selection, we introduced uTCR-E into ETPs from two independent thymic donors and cultured them in the TS system for 6 weeks. In both donors, mTRBC⁺ cells were enriched among mature CD8SP (**Fig. 4L**), indicating preferential selection of uTCR-E-expressing cells during UTC differentiation. Together, those findings suggest that CD1c expressed by developing thymocytes mediates the agonist selection of this CD1c-restricted autoreactive TCR.

## Discussion

Previous studies identified PD-1^+^ CD8αα^+^ TCRαβ^+^ UTCs as a polyclonal, agonist-selected T-cell lineage (Verstichel et al., 2017; Billiet et al., 2023), but the role of their TCRs in lineage differentiation and their antigen specificities remained largely unknown. This study provides functional evidence that TCR specificity determines differentiation to the PD-1^+^ CD8αα^+^ TCRαβ^+^ UTC lineage. In addition, we show evidence for the remarkable diversity in their antigen-recognition properties encompassing β2m-dependent HLA and non-HLA as well as HLA class II molecules. Finally, we show that UTC-derived TCRs recognize autologous and allogeneic human cells at high frequency suggesting autoreactivity to structures of limited polymorphism. Together, these findings suggest that PD-1^+^ CD8αα^+^ TCRαβ^+^ UTCs share a common TCR-dependent developmental pathway despite their diverse antigen specificities and HLA restrictions.

An important question is which cells provide the selecting signals during UTC development. Unlike conventional T cells, which undergo positive selection mainly on thymic epithelial cells, iNKT and MAIT cells can be selected by CD1d- or MR1-expressing double-positive (DP) thymocytes (Seach et al., 2013; Koay et al., 2016). In mice, hematopoietic APCs have also been identified as major providers of selecting signals for CD8αα IEL precursors, although their selection is not restricted to a particular hematopoietic APC subset (Kurd et al., 2021; Lee et al., 2021; Joannou and Baldwin, 2023). Our findings suggest that the PD-1^+^ CD8αα^+^ TCRαβ^+^ UTC lineage is also selected by thymocyte-thymocyte interactions. Lineage-committed CD4ISP and proliferating DP precursors retained the capacity to generate mature UTCs in the TSC system, which lacks human thymic epithelial cells and professional antigen-presenting cells. Genetic disruption of β2m in human hemopoietic progenitors profoundly impaired UTC development. Furthermore, UTC-derived TCRs recognized both cells from developing TSCs and freshly isolated thymocytes. Together, these observations support a model in which developing thymocytes provide the signals required for UTC agonist selection.

Despite similarities in agonist selection, UTCs differ from iNKT and MAIT cells in their developmental programs. SLAM-SAP signaling drives induction of the transcription factor PLZF (ZBTB16), which contribute to iNKT and MAIT cell differentiation (Griewank et al., 2007; Koay et al., 2019; Legoux et al., 2019). However, human UTCs are characterized by the expression of Helios (IKZF2) rather than PLZF (Billiet et al., 2023). Thus, thymocyte-thymocyte interactions alone do not determine lineage identity. Mayans et al. (2014) proved that mouse IEL-derived TCRs with diverse MHC recognition properties can drive differentiation into the same unconventional T cell lineage. Here, the ability of UTC-derived TCRs, but not conventional TCRs, to drive UTC differentiation under the same culture conditions indicate that the TCR is a key determinant of UTC lineage choice. This is consistent with studies of murine CD8αα IEL development, in which the strength of TCR-ligand interactions play an important role determining the fate of self-reactive thymocytes (Kurd et al., 2021; Joannou and Baldwin, 2023).

Unlike MAIT and NKT cells, PD-1^+^ CD8αα^+^ TCRαβ^+^ UTC display a polyclonal TCR repertoire enriched for sequence features associated with self-reactivity (Billiet et al., 2023; Daley et al., 2019). This is in line with our observation that a multitude of antigen presentation structures are used by this population. In mice studies, Leishman et al. (2002) showed that CD8αα IELs can express either MHC-I- or MHC-II-restricted TCRs, while McDonald et al. (2015) identified TCRs with broad MHC cross-reactivity among strongly self-reactive thymocytes, some of which differentiated into unconventional IELs. Our findings extend these findings to human UTCs. Individual uTCRs recognized cells from distinct donors, while recognition of autologous cells provided direct evidence of their autoreactivity. Such broad reactivity suggests that some uTCRs recognize self-antigenic structures of limited polymorphism. Notably, broad self-reactivity is not restricted to the most expanded clonotypes. Beyond the MHC-I- and MHC-II-dependent recognition previously described for murine IELs, we identified a CD1c-dependent uTCR that both recognizes developing thymocytes and drives UTC differentiation. These observations identify CD1c as a candidate selecting molecule for at least some of the UTCs, although the direct involvement of CD1c in thymic selection remains to be confirmed. Given the absence of CD1c in mice, our findings also point to an additional antigen-presentation pathway involved in agonist selection in humans. Together, these findings indicate that the functional characteristics of human UTC-derived TCRs include diverse antigen-recognition properties and broad autoreactivity.

During agonist selection of murine CD8αα IEL precursors, strongly self-reactive thymocytes downregulate CD4 and CD8β following agonist stimulation, thereby reducing their sensitivity to self-MHC and allowing them to escape clonal deletion (McDonald et al., 2014, 2018). Unlike murine CD8αα IELs, however, human UTC maturation is accompanied by the loss of CD4 and only partial downregulation of CD8β. Coreceptor downregulation during UTC development may modulate the strength of self-reactive TCR signaling and thereby facilitate survival during agonist selection without completely abolishing the self-reactive potential of these TCRs after maturation. Therefore, the UTCs retain their autoreactivity in the periphery.

However, the retained autoreactivity of UTC-derived TCRs cannot be attributed solely to residual coreceptor expression. In conventional T cells, CD4 and CD8αβ coreceptors enhance TCR signaling through their interactions with MHC-II and MHC-I molecules, respectively. In contrast, murine agonist-selected CD8αα IELs can express either MHC-I- or MHC-II-restricted TCRs, regardless of their CD8 phenotype (Leishman et al., 2002). Similarly, we identified both MHC-I- and MHC-II-dependent TCRs in mature human CD8⁺ UTCs. These uTCRs mediated target recognition when expressed in either CD4⁺ or CD8⁺ T cells, indicating that their recognition does not strictly require the corresponding coreceptors. Nevertheless, differences in reactivity between CD4⁺ and CD8⁺ T cells, together with the preferential expansion of uTCR-expressing T cells according to their MHC recognition properties, suggest that conventional coreceptor-MHC interactions may still enhance uTCR-mediated responses. Thus, although UTC lineage differentiation is not strictly determined by the conventional relationship between MHC specificity and coreceptor expression, coreceptor downregulation may provide a mechanism to modulate rather than eliminate autoreactivity. The physiological function of this retained TCR-mediated autoreactivity in UTCs remains unclear, particularly since these cells also express several activating NK receptors that may mediate self-recognition.

uTCR-E provides an example of how UTC self-reactivity might contribute to both thymic development and ligand recognition after maturation. This uTCR recognized thymocytes, B cells, and several malignant cell lines. Its broad reactivity suggests that uTCR-E may recognize CD1c itself or a widely distributed endogenous lipid binding to CD1c (Huang et al., 2023), rather than a specific lipid antigen. Previous studies have shown that some CD1c-autoreactive TCRs recognize the CD1c protein surface with little dependence on the carried lipid, whereas others document specific lipid antigens (Mansour et al., 2016, Wun et al., 2018; Szoke-Kovacs et al., 2025; Cao et al., 2026). The limited polymorphism of CD1c may also explain why clone E recognizes cells from genetically unrelated donors. Importantly, CD1c-specific recognition has been linked to different immune processes. CD1c-restricted T cells can bind leukemia-associated lipid antigens and mediate antitumor responses (Lepore et al., 2014; Consonni et al., 2021), while recent work suggests that CD1c-autoreactive T cells may also respond to infected antigen-presenting cells (Milton et al., 2026). These studies indicate that CD1c-dependent self-reactivity plays a role in resistance to cancer and infectious agents depending on the target cells and their physiological state. We suggest that UTCs with broadly self-reactive TCRs may participate in immune surveillance or interactions with surrounding cells under normal conditions, while responding differently to infected, stressed, or transformed cells. However, uTCR-E also recognizes healthy CD1c-expressing cells, and its physiological function remains unknown. One possibility is that inhibitory NK receptors expressed by UTCs keep TCR-mediated autoreactivity in check under physiological conditions, whereas the presentation by CD1c of more potent lipid antigens, such as those accumulating in malignant cells, may generate TCR signals strong enough to overcome this inhibition. A similar interplay between CD1d-dependent TCR stimulation and inhibitory NK receptor signaling has been described in iNKT cells (Ota et al., 2005; Nowak et al., 2010). Such a mechanism could allow UTCs to discriminate between healthy and pathological cells despite retaining broadly self-reactive TCRs. Its recognition of developing thymocytes further suggests that the same antigen-presenting pathways involved in UTC selection may remain relevant after maturation, even if the selecting and activating ligands are not identical. Together, our findings support the idea that human UTCs share a common agonist-selection-associated developmental pathway while retaining diverse TCR specificities that may support different immune functions in peripheral tissues.

There are some important caveats regarding our study. Most of the studied TCRs were derived from UTCs generated in TSCs rather than directly isolated from the human thymus. Nevertheless, the phenotypic and transcriptional similarities between TSC-derived and thymic UTCs, their shared TCR repertoire features and clonotypes, and the similar recognition properties observed among the tested TCRs support the biological relevance of the TSC system as a model of human UTC development. In addition, the relatively small and selected set of TCRs may not fully represent the diversity of the uTCR repertoire.

Despite this limitation, we identified TCRs with distinct dependencies on HLA class I, MHC class II and CD1c molecules. Finally, although our results demonstrate the self-reactivity of UTC-derived TCRs, how this reactivity is regulated in mature UTCs in vivo remains unclear. In particular, further studies are needed to understand how activating and inhibitory NK receptors regulate TCR-mediated responses. This will help clarify the role of UTCs in maintaining tissue homeostasis and in responding to infection, cellular stress or malignant transformation.

## Acknowledgements

We thank Prof. T. Taghon (UGent, Belgium), Dr. N. Lambrechts (VITO, Mol, Belgium) and Prof. S. Goossens (UGent, Belgium) for generously providing cell lines. We thank Prof. O. Lantz (Institut Curie, France) and Prof. D. Lambrechts (KU Leuven, VIB, Belgium) for insightful discussions and valuable suggestions throughout this study. We are grateful to Prof. W. Scheper (NKI, Netherland) for kindly providing the plasmids and sharing the TCR cloning protocol. We thank the VIB Single Cell Core (Ghent, Belgium) for their technical assistance with single-cell RNA and TCR sequencing and data analysis. We also thank UGent Core Flow Cytometry for their help with flow cytometry and cell sorting.

## Methods

### Sample processing

Human postnatal thymus (PNT) was obtained from children (0-8 years) that underwent cardiac surgery. Human peripheral blood samples were obtained from the Red Cross Vlaanderen according to the national legislation concerning the use of human rest material. The study was approved by the Medical Ethics Committee of Ghent University Hospital (approval no.ONZ-2024-0032). All samples were used after informed consent had been obtained in accordance with the Declaration of Helsinki. For the experiments regarding to ThymoSphere (TS) cultures, 6 donors for PNT samples were used. For the single-cell sequencing experiments, 2 donors for PNT samples were used. For the generation of B-LCL, 3 donors for PNT samples were used. For TCR reactivity assays, 8 donors for PBMC samples were used. PBMCs were isolated using density-gradient centrifugation (LymphoPrep; Axis-Shield, 1114547).

### Isolation of thymic precursors

Thymic precursors cells were obtained from PNT tissue via mechanical dissociation. Following overnight incubation at 4°C in cIMDM (IMDM medium supplemented with 1% penicillin-streptomycin, 1% glutamine and 10% fetal calf serum), thymocytes were isolated by density-gradient centrifugation (LymphoPrep; Axis-Shield, 1114547). Cells were subsequently labeled with fluorochrome-conjugated antibodies and sorted by FACS sorting (**Fig.S1A, S1B**) (BD FACSAria Fusion, BD Biosciences).

### Culture conditions of thymic precursors, T cells, and cell lines

After FACS sorting, thymic precursors cells were directly used to setup TS culture, or cultured at in cIMDM containing 10ng/mL IL-7 and 5ng/mL SCF for no more than 2 days for gene editing or retroviral transduction. T cells were cultured in cIMDM containing 10ng/mL IL-7 and 10ng/mL IL-15. MS5-DLL4 cell line, a kind gift from Prof. T. Taghon (UGent, Belgium), was cultured in α-MEM medium supplemented with 1% penicillin-streptomycin, 1% glutamine and 10% fetal calf serum. The JY (obtained from the American Type Culture Collection, ATCC) and related cell lines were cultured in cIMDM.

The THP-1 cell line was a kind gift from Dr. N. Lambrechts (VITO, Mol, Belgium). The SUPT-1, MOLT-4, HPB-ALL and P12-Ichikawa cell lines were kind gifts from Prof. S. Goossens (UGent, Belgium). The Jurkat cell line was a kind gift from Prof. D. Vermijlen (ULB, Belgium). Those tumor cell lines were cultured in RPMI supplemented with 1% penicillin-streptomycin, 1% glutamine and 20% fetal calf serum. Cells cultured with IMDM-based medium were incubated at 37°C and 7% CO_2_. MS5-DLL4 cells and cell lines cultured with RPMI-based medium were incubated at 37°C and 5% CO_2_.

### Generation of ThymoSphere (TS) culture and thymic precursors differentiation in TS system

Human UTC differentiation was performed using the TS culture system based on MS5 stromal cells expressing the Notch ligand DLL4 (MS5-DLL4), as previously described (Billiet et al., 2024). Human thymic CD34+ hematopoietic progenitors (HPCs), early T-cell progenitors (ETPs), CD4 immature single-positive (CD4ISP) thymocytes, and double-positive (DP) blasts were isolated by FACS sorting (BD FACSAria Fusion). MS5-DLL4 were harvested using trypsin and resuspended in RPMI. To generate spheroids, 15,000 thymic precursors and 1,920,000 MS5-DLL4 were resuspend in 500 μL TS medium (RPMI supplemented with 4% B-27 supplement, 30 μM L-ascorbic acid, 1% penicillin/streptomycin, 1% GlutaMAX supplement, 5 ng/mL FLT3-L, and 5 ng/mL IL-7 (See details in **Table S4**), and then transferred to the agarose-based microwell-containing wells (TS-400). Cultures were settled for 24h before being transferred onto hydrophilic 0.4 μm Millicell insert (Millipore, PICM0RG50) in a 6-well plate containing 1 mL TS medium. Plates were cultured for several weeks at 37°C, 5% CO_2_ and TS medium was refreshed 2 times a week.

For TS cultures requiring continuous monitoring of development, including those containing various thymocyte precursors or ETPs transfected with TCRs, 50,000 to 100,000 cells were harvested from the culture each week for phenotypic analysis via flow cytometry. For TS cultures that require the quantification of absolute cell numbers, the entire culture was harvested and counted.

### B-LCL immortalized B cells from thymic cells

Immortalized B cell lines were generated from fresh thymic cells suspension by Epstein-Barr virus (EBV) transduction. Thymic cells suspension was obtained as described above. The original frequency of thymic B cell was measured by flow cytometry (BD FACSymphony A3, BD Biosciences) after labeled with anti-human CD19-PE antibody. The EBV viral suspension was produced by our laboratory. Cells were incubated for 2 hours at 37°C in a warm water bath with EBV viral suspension in cRPMI medium (RPMI supplemented with 1% penicillin-streptomycin, 1% glutamine and 10% fetal calf serum). After incubation, add one volume of fresh cRPMI and PHA (R30852801, Thermo Fisher) to a final concentration of 10 μg/mL. Cells were cultured for 3 weeks and refreshed with cRPMI every 3 days until the B cells had overgrown other cell populations. The presence of immortalized B cells was measured via flow cytometry. After immortalization, B-LCLs were cultured in cIMDM at 37°C and 7% CO_2_.

### Gene editing of thymic precursor cells and B-LCLs

HPCs and ETPs were pre-cultured for 24h before nucleofection, according to the protocol of Pille et al., 2024. Briefly, RNPs were formed by co-incubating SP-Cas9-NLS nuclease (VIB Protein Core, JP250724) and sgRNAs (synthesized by Integrated DNA Technologies, **Table S2**) at 25°C for 10 min. 200,000 to 1,000,000 cells were resuspended in 20 μL electroporation mix (16.4 µL electroporation buffer (P3) + 3.6 µL supplement (Amaxa P3 Primary Cell 4D-Nucleofector X Kit S, Lonza) with 1.3 μL RNP complex. To abolish MHC class II (HLA-DR, -DP, and -DQ) expression, sgRNAs targeting CIITA were used (Mattapally et al., 2018). For the combined knockout of classical MHC class I molecules (HLA-A, -B, and -C), sgRNAs targeting HLA-A, HLA-B, and HLA-C (Parent et al., 2021) were separately complexed with Cas9 protein to form RNP complexes. The three RNP preparations were subsequently combined at molar ratio of 1:1:1 in electroporation buffer. Electroporation was carried out by Lonza 4D Nucleofector, DZ100 program was used for HPCs and ETPs while EH115 program was used for JY and B-LCLs. After electroporation, cells were transferred to IMDM supplemented with 1% glutamine and 10% fetal calf serum and incubated at 37°C, 7% CO_2_ for 24h.

For HPCs and ETPs, cells were subsequently transferred to 24-well plates containing MS5-DLL4 monolayer and cultured in cIMDM supplemented with 10 ng/mL IL-7 and 5 ng/mL SCF. After 2 days of culture, the gene-knockout cells were FACS sorted (BD FACSAria Fusion) with staining for anti-human B2M-PECy7, HLA-DR/DP/DQ-APC, and CD45-BV510. The cells were then seeded into TS culture immediately after sorting. For JY and B-LCL cell lines, cells were cultured in cIMDM for 6 days and subsequently FACS sorted with relative fluorochrome-conjugated antibodies.

### Antibody-mediated blocking assay in TS culture

ThymoSphere cultures were initiated from thymic HPCs as described above. After 3 weeks of culture, developing cells from multiple culture inserts of the same donor were harvested, pooled, and reseeded at 200,000 cells per well in 24-well plates pre-seeded with MS5-DLL4 monolayer (100,000 per well). Cultures were maintained in TS medium supplemented with anti-β2M (clone B1.1G6, 10 µg/mL), anti-MHC class II (clone PDV5.2, 10 µg/mL), or the corresponding isotype control antibodies, with 6 wells per condition. Fresh TS medium containing the respective antibodies was refreshed every 2–3 days. Cells were harvested weekly and transferred onto freshly prepared MS5-DLL4 monolayers. One well per condition was collected weekly for flow cytometric phenotyping. Antibody treatment was maintained until week 7 of differentiation.

### TCR cloning

Paired TCRα and TCRβ sequences were obtained from single-cell TCR sequencing of human UTCs. Selected TCR sequences were codon-optimized and synthesized as eBlocks by Integrated DNA Technologies. The murine TCRβ constant-chain fragment was PCR-amplified from the vector backbone using the following primers: mTRBC-F: 5’-GAAGACTCGAGGACCTGCG-3’; mTRBC-R: 5’-GAAGACATCTCCACGTCGCC-3’. Gene fragments were cloned into a modified pMP71 retroviral vector, which was a kind gift from Prof. W. Scheper (NKI, Netherland), by Golden Gate assembly (Scheper et al., 2019; Cattaneo et al., 2023). The constructs contained human TCR variable regions fused to murine TCR constant regions to minimize mispairing with endogenous TCR chains and facilitate detection of the introduced TCRs. The TCRα and TCRβ chains were linked by T2A peptide, and a puromycin resistance gene was incorporated into the vector for selection of transduced cells. Control conventional TCR constructs targeting at CMVpp65, HA2, and GP100 peptides were generated using the same strategy. SnapGene software (version 8.0.1) was used for vector sequence analysis, Golden Gate fragment design, and alignment of sequencing reads for construct verification.

### Retroviral transduction of TCRs

Retroviral particles were produced by transfecting Phoenix A packaging cells with the corresponding pMP71-TCR plasmids by calcium phosphate-mediated transfection, as previously described (De Munter et al., 2020). Virus-producing Phoenix A cells were selected on 2 μg/mL puromycin for 6 days. Retrovirus-containing supernatants were collected at Day8 and Day12 and stored at −80 °C for further use.

Activated T cells were generated by stimulating PBMC with 10μL/million cells Immunocult Human CD3/CD28/CD2 T cell activator (STEMCELL Technologies, Vancouver, Canada) in the presence of 10 ng/mL IL-15 and 10 ng/mL IL-7 in cIMDM, cultured at 37°C and 7% CO_2_ for 72h. The percentage of T cells were measured by flow cytometry with anti-human CD3-APCFire, CD4-PerCP and CD8-APC. After 72h, activated T cells were transduced with retroviral supernatants using spinoculation in retronectin-coated plates. Transduced cells were enriched by puromycin selection (2 μg/mL) for 5 days, then immediately used for TCR reactivity test or be subsequently expanded with irradiated feeder cells. Expression of the introduced TCRs was assessed by flow cytometry using anti-murine TCRβ constant region (mTRBC) antibody.

For experiments investigating TCR-dependent thymic differentiation, sorted human early T-cell progenitors (ETPs) were pre-incubated 24 h in cIMDM containing 10ng/mL IL-7 and 5ng/mL SCF, and transduced with the indicated TCR constructs using spinoculation in retronectin-coated plates. Transduced ETPs were subsequently cultured in the ThymoSphere system as described above. Target TCR expression and cellular differentiation were evaluated by flow cytometry at week1, week3, week4, week5 and week6.

### T cell expansion with feeder cells

TCR-transduced T cells following puromycin selection were expanded using irradiated feeder cells as previously described (Bonte et al., 2021; Ingels et al., 2024). 150,000 T cells were co-cultured with 1,000,000 irradiated allogenic PBMCs ([40] Gy) and 100,000 irradiated JY cells ([50 Gy]) in cIMDM supplemented with 1 μg/mL phytohemagglutinin (PHA). Fresh medium cIMDM containing IL-7 and IL-15 was added to the culture every 3 days, keeping the end concentration of IL-7 and IL-15 at 10 ng/mL. After 14 days of expansion, T cells were harvested for subsequent experiments.

### TCR reactivity assay

TCR reactivity was assessed by surface CD137 upregulation following co-culture with target cells (Ingels et al., 2024). Target cells were labeled with 0.5 µM CellTrace Violet (CTV) for 20 min at 37 °C to distinguish them from effector T cells. TCR-transduced T cells were co-cultured with the indicated target cells at an effector-to-target ratio of 2:1 (100,000 T cells and 50,000 target cells per well) in 96-well U-bottom plates for 18–20 h at 37 °C, in cIMDM without cytokines. Mock-transduced T cells and cultures without target cells served as negative controls, while stimulation with plate-bound anti-CD3 and soluble anti-CD28 (2 μg/mL) served as a positive control. Following co-culture, cells were stained with a viability dye and antibodies against CD3, CD4, CD8, mTRBC, and CD137. TCR-dependent activation was quantified by flow cytometry as the percentage of CD137⁺ cells among live CTV⁻CD3⁺mTRBC⁺ T cells.

### Flow cytometry

Surface staining was performed in PBS with 1% FCS, using antibody dilutions recommended by the suppliers. Intracellular and intranuclear staining was performed using Cytofix/Cytoperm Fixation/Permeabilization Kit (554714; BD Biosciences) and Foxp3/Transcription Factor Staining Buffer Set (00-5523-00; eBioscience) according to the manufacturers’ protocol. Dead cells were excluded using propidium iodide (PI) or Fixable Viability Dye eFluor 506 (65-0866-18; Thermo Fisher Scientific). Flow cytometric analysis was performed on BD FACSymphony A3, and cell sorting was performed using BD FACSAria Fusion. Data were acquired using FACSDiva (BD Biosciences) and analyzed with FlowJo (Tree Star). All antibodies used in this study are listed in **Table S3**.

### Single-cell RNA and TCR sequencing

Thymus-derived UTCs (UTC-PNT) and TS-derived UTCs collected after 7 weeks of culture (UTC-TS) were isolated from two independent donors by FACS sorting. Sorted cells were processed for single-cell RNA and paired TCR sequencing at the VIB Single Cell Core (Ghent, Belgium). Single-cell 5′ gene expression and TCR V(D)J libraries were generated using the GEM-X Universal 5′ Gene Expression v3 platform with on-chip multiplexing (OCM; 10x Genomics), according to the manufacturer’s instructions. Briefly, cell suspensions were loaded separately onto GEM-X OCM chips, allowing up to 4 samples to be multiplexed using sample-specific barcoded gel beads without antibody-based sample hashing. Following GEM generation, reverse transcription and cDNA amplification, gene expression and TCR V(D)J libraries were prepared using the corresponding 10x Genomics reagents. Libraries were sequenced on Illumina NovaSeq6000.

Single-cell transcriptomic data were processed using Seurat (v5.4.0). Low-quality cells were excluded using a normalized median absolute deviation (NMAD)-based approach. Cells with detected gene numbers or total UMI counts deviating by more than 5 NMADs from the median in either direction, or mitochondrial transcript percentages exceeding the median by more than 15 NMADs, were excluded. Gene expression counts were normalized using the LogNormalize method with default parameters. The 2,000 most variable genes were identified using FindVariableFeatures, followed by centering and scaling using ScaleData. Principal component analysis (PCA) was performed, and the first 30 principal components were used for UMAP visualization. Cells were clustered at a resolution of 0.8 and annotated based on the expression of established lineage- and differentiation-associated marker genes (**Table S5**).

TCRα and TCRβ sequences were retrieved from the Cell Ranger V(D)J output. For cells with multiple TRA or TRB sequences, the primary chain was selected based on the highest UMI count. TCR clonotypes were defined by unique combinations of paired TRA and TRB CDR3 amino acid sequences (**Table S6**).

The nucleotide sequences of the selected TCRα and TCRβ chains were analyzed using IMGT/Junction Analysis to characterize their V(D)J recombination junctions, including germline gene contributions and inferred P- and N-nucleotide additions (**Table S1**).

### Statistics

Statistical analyses were performed using Prism (version 10.3.1; GraphPad Software). Statistical tests used were specified in the corresponding figure legends. P values <0.05 were considered statistically significant.

## Data availability

The single-cell RNA sequencing and TCR sequencing datasets generated in this study have been deposited in the NCBI Gene Expression Omnibus (GEO) database under accession number GSE356688. All data and materials supporting the findings of this study are available from the corresponding author upon reasonable request.

## Code availability

No new algorithms were developed in this study. Custom R scripts used for single-cell transcriptomic and TCR repertoire analyses are available from the corresponding author upon reasonable request.

## Use of artificial intelligence

ChatGPT (OpenAI) was used to assist with language editing, translation and manuscript organization. ChatGPT was also used to assist with R code development and troubleshooting. All AI-assisted content was critically reviewed and revised by the authors, who take full responsibility for the final manuscript.

## Competing interests

The authors declare no competing interests.

## Fundings

This work was supported by the Research Foundation Flanders (FWO) grants (FWOOPR2024006701 and G0A1D24N), personal FWO grant (12AP724N to Stijn De Munter, 1S42225N to Eva Pascal, 1SH4924N to Lucas Deseins), and WELBIO investigator program (WELBIO-CR-2022A-15, to David Vermijlen).

## Author contributions

K.Z. and B.V. designed the study. K.Z. performed the experiments, analyzed and interpreted the data, prepared the figures and wrote the manuscript. G.G. assisted with experiments. T.M. and N.V. supported data processing and analysis. E.P., L.D., R.D.V., J.I., and S.D.M. contributed to methodological discussions and provided experimental advice. D.V. contributed to data interpretation and critically revised the manuscript. B.V. supervised the study, acquired funding and revised the manuscript. All authors have read and approved the final manuscript and agreed to its submission for publication.

---

**Fig. S1.**
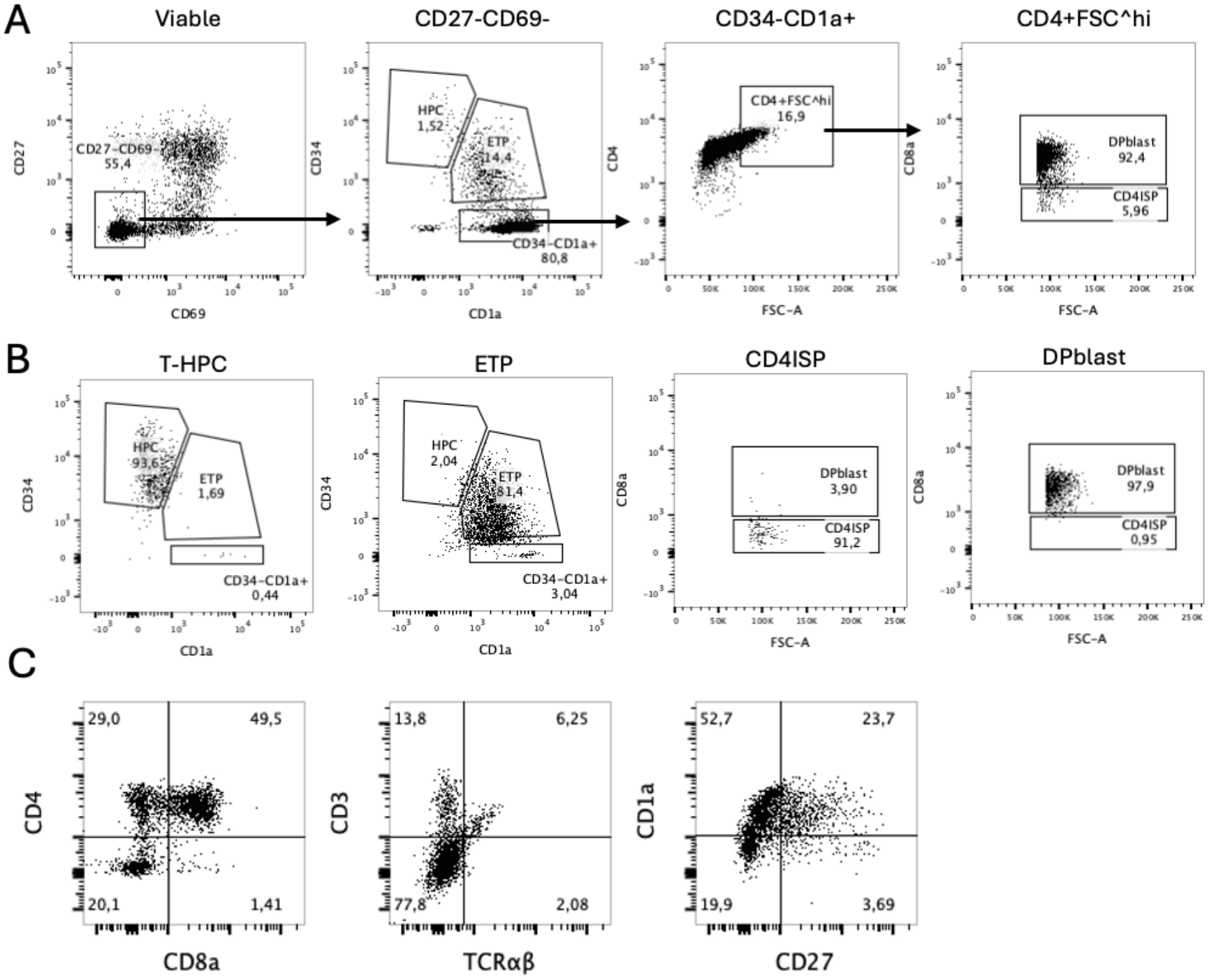
Flow cytometric sorting and characterization of thymic precursors. (A) Flow cytometric gating strategy for sorting thymic precursor populations. (B) Representative flow cytometry plots showing the purity of sorted populations. (C) Representative flow cytometry plots showing the phenotype of thymic precursors after three weeks of ThymoSphere (TS) culture initiated with hematopoietic progenitor cells (HPCs). Cells were gated on viable cells.

**Fig. S2.**
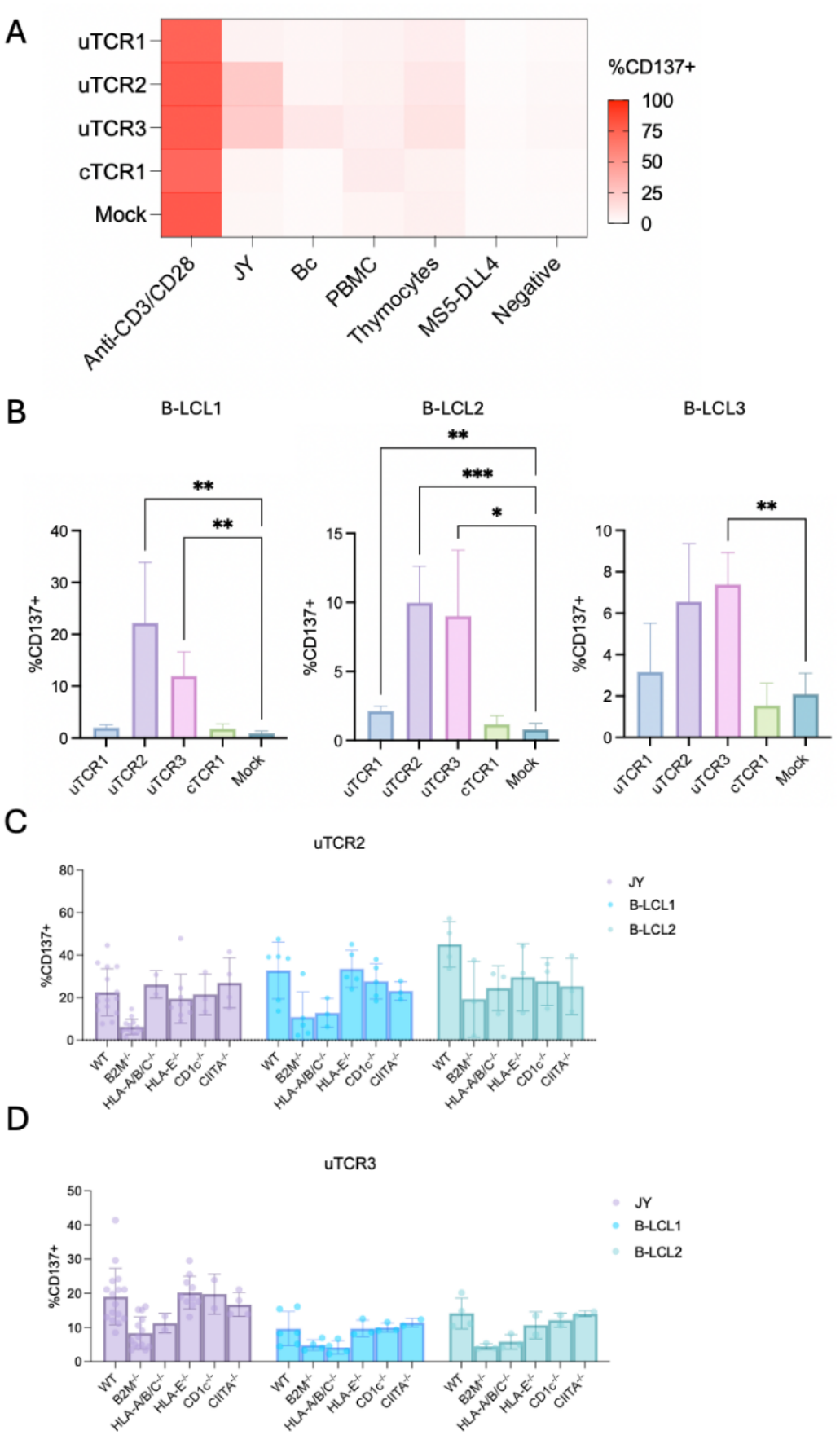
Extended characterization of uTCR-mediated B-cell recognition. (A) Heatmap summarizing the activation of peripheral blood T cells expressing three UTC-derived TCRs (uTCR1-3), a CMV-specific conventional TCR (cTCR1), or mock control following stimulation with anti-CD3/CD28 (positive control) or co-culture with JY cells, primary B cells, PBMCs, freshly isolated thymocytes, MS5-DLL4 stromal cells, or no target cells (negative control). TCR activation was assessed by flow cytometric quantification of the percentage of CD137⁺ T cells. Color intensity represents the magnitude of TCR activation. Data are representative of 3 independent experiments. (B) Reactivity of uTCR1-3 against EBV-transformed B-lymphoblastoid cell lines derived from three independent donors (B-LCL1-3). Peripheral blood T cells expressing uTCR1-3, cTCR1, or mock control were co-cultured with the indicated B-LCLs. TCR activation was quantified as the percentage of CD137⁺ T cells. Data are presented as mean ± SD. Statistical significance was determined using a mixed-effects model fitted by restricted maximum likelihood (REML), followed by Dunnett’s multiple-comparisons test for the indicated comparisons. ns, not significant; P < 0.05; *P < 0.01; **P < 0.001; ***P < 0.0001. (C-D) Extended analysis of antigen-presenting pathway dependencies in uTCR2 (C) and uTCR3 (D). TCR-expressing T cells were co-cultured with wild-type (WT) or genetically modified JY, B-LCL1, and B-LCL2 target cells deficient in β2-microglobulin (B2M), classical HLA class I molecules (HLA-A/B/C), HLA-E, CD1c, or CIITA, as indicated. TCR activation was assessed by flow cytometric quantification of CD137⁺ T cells.

**Fig. S3.**
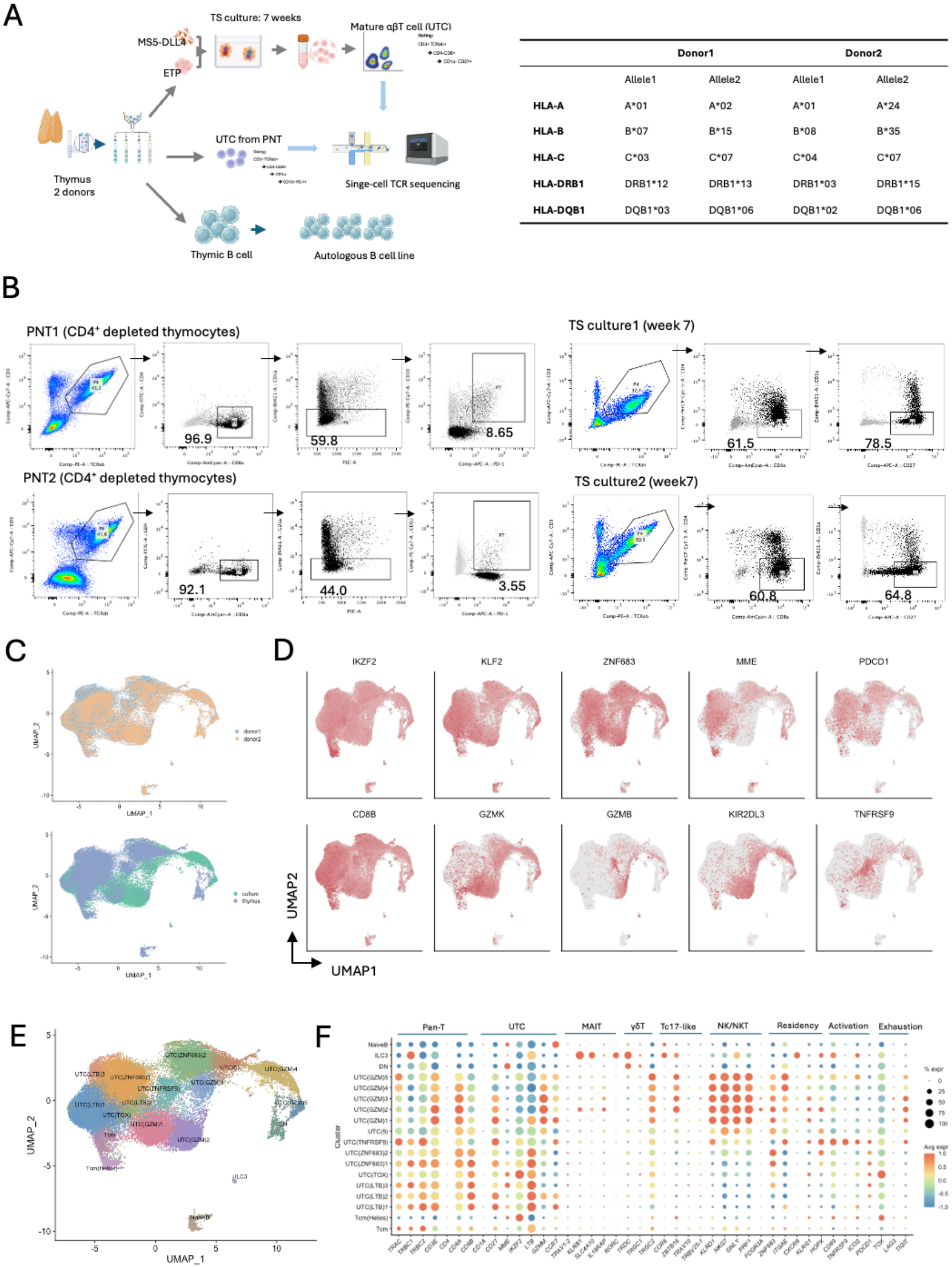
Single-cell transcriptomic characterization of thymus-derived and TS-derived UTCs. (A) Schematic overview of the experimental workflow for matched pediatric thymus (PNT)-derived and ThymoSphere (TS)-derived UTC samples from two donors, together with HLA typing information. (B) Flow cytometric gating strategies for UTC isolation. PNT-derived UTCs were sorted from CD4-depleted thymocytes as CD3⁺TCRαβ⁺CD4⁻CD8α⁺CD10⁺PD-1⁺ cells, whereas TS-derived UTCs were sorted from week 7 cultures as CD3⁺TCRαβ⁺CD4⁻CD8α⁺CD1a⁻CD27⁺ cells. (C) UMAPs showing cell distribution by donor (top) and sample origin (bottom). (D) UMAPs showing the expression of representative UTC marker genes. (E) Manual annotation of the 18 transcriptionally defined clusters. (F) Dot plot showing the expression of lineage-associated marker genes across clusters. Dot color represents scaled average expression, and dot size indicates the percentage of expressing cells.

**Fig. S4.**
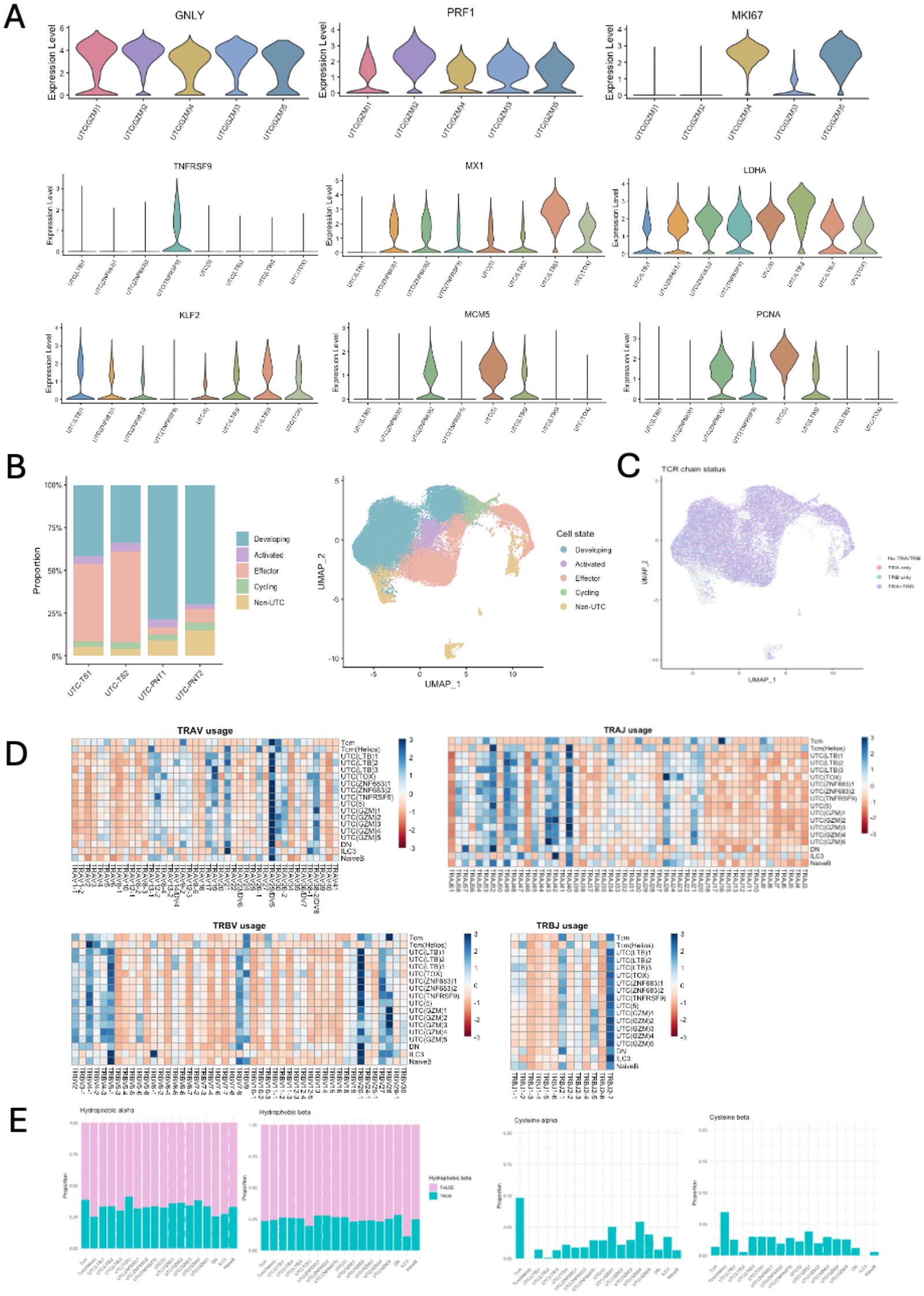
Transcriptional and TCR repertoire characteristics of human UTCs. (A) Violin plots showing the expression of representative marker genes across UTC clusters, with effector UTC markers in the first row and markers of other UTC subsets in the second and third rows. (B) Proportions of UTC and non-UTC populations across the four samples (left) and their distribution on the UMAP (right). (C) UMAPs showing cells with productive paired αβTCR sequencing reads. (D) Heatmaps showing TRAV, TRAJ, TRBV and TRBJ gene usage identified by single-cell TCR sequencing (scTCR-seq). (E) Quantification of hydrophobic amino acid doublet and cysteine indices in TRA and TRB CDR3 sequences across clusters. The two left panels show hydrophobic amino acid doublet indices for TRA and TRB, respectively, and the two right panels show the corresponding cysteine indices.

**Fig. S5.**
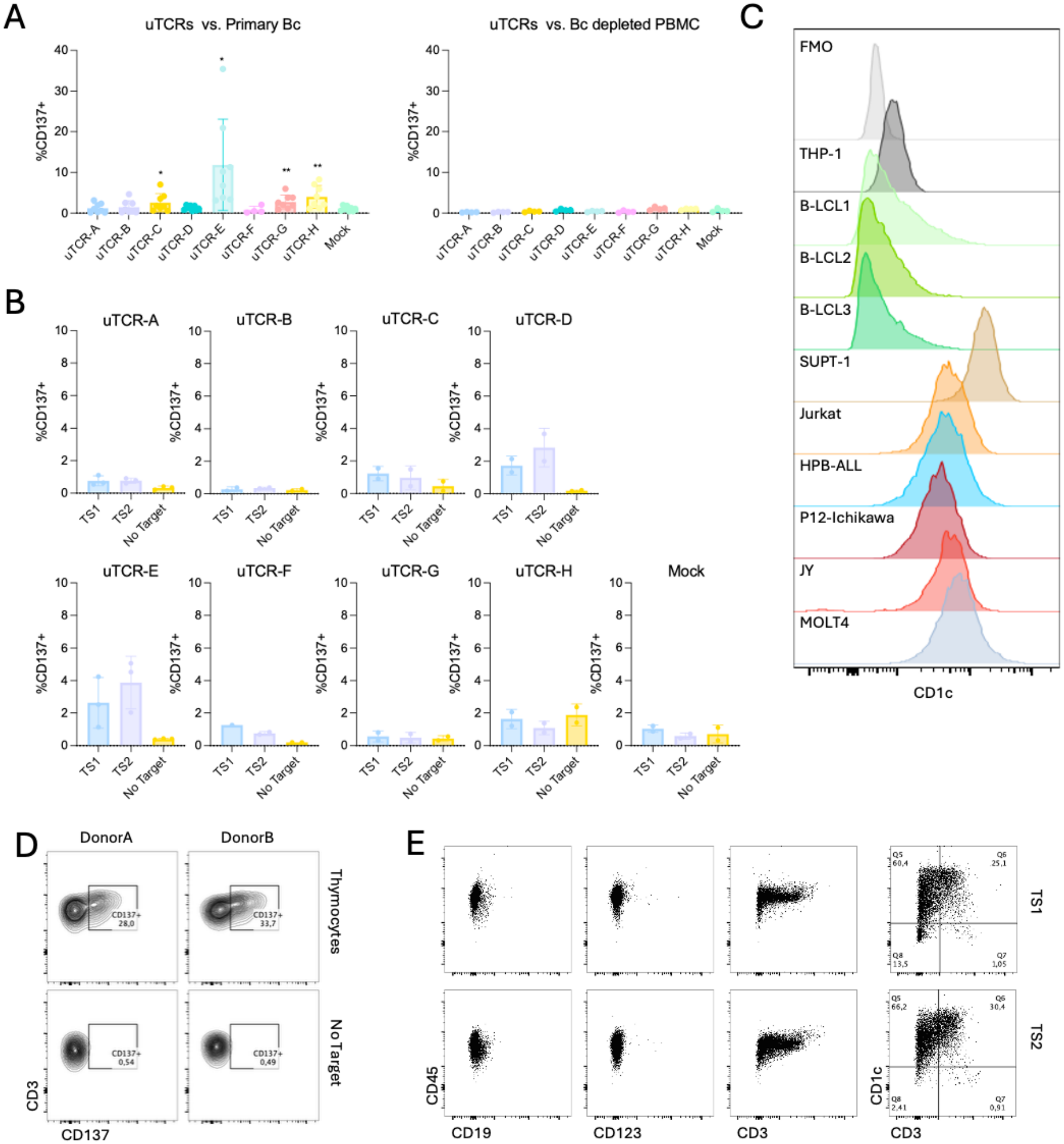
Additional characterization of uTCR reactivity and CD1c expression (A) Reactivity of uTCRs against peripheral blood-derived B cells and matched B-cell-depleted PBMCs from the corresponding donors. (B) Reactivity of uTCRs against cells harvested from week3 TS cultures. TS1 and TS2 correspond to Donor 1 and Donor 2 used for scRNA-seq and scTCR-seq, respectively. (C) Flow cytometric analysis of CD1c expression across different tumor cell lines. (D) Representative flow cytometry plots showing uTCR-E reactivity against freshly isolated allogeneic thymocytes. PBMC T cells from two independent donors (Donor A and Donor B) were transduced with uTCR-E and cocultured with thymocytes (top) or cultured without target cells (bottom). (E) Flow cytometric plot of cells harvested from week3 TS cultures, showing the absence of detectable CD19⁺ B cells and CD123⁺ cells, together with high CD1c expression on developing thymocytes.

## Notes

### Competing Interest Statement

The authors have declared no competing interest.

